# Systematic definition of position-dependent transcription factor function

**DOI:** 10.64898/2026.12.13.773684

**Authors:** Mackenzie K. Meyer, Oluwadamilola J. Olanrewaju, Bailey Chabot, Sven Heinz, Max Chang, Christopher Benner, Sascha H. Duttke

## Abstract

Transcription factor (TF) binding sites are the key regulatory sequences in our genome. Intriguingly, most TFs can act as activators and repressors of transcription depending on the exact position of their binding site. Here, we systematically mapped the spatial grammar of human TF binding site function at nucleotide resolution by autonomously assaying 68 TF binding sites and four core promoter elements across 123 positions. We found each binding site had a characteristic spatial profile, most with both activating and repressing positions. Where the TF was active, the positional rules of its cognate binding site were largely conserved across cell types. Many autonomous binding sites potently directed transcription initiation, often in a dispersed initiation pattern. Initiation preference of every TF binding site was influenced by local initiator-like sequence preferences, although to varying degrees. Whereas TATA and PSE imposed highly constrained initiation registers, other sites like NRF1, ETS, and p53 supported greater positional flexibility. Thus, transcription start site selection reflects an interplay between TF binding-site positioning, spatial tolerance of the bound TF, and local DNA sequence. Together, these findings establish spatial grammar as a measurable property of individual TF binding sites that guides strength and selection of TSSs.

## INTRODUCTION

Regulatory elements, such as promoters or enhancers, are often composed of strikingly similar assortments of sequence-specific transcription factor (TF) binding sites (1–3), yet drive distinct patterns of transcription. Understanding how this shared vocabulary of TF binding sites encodes distinct gene expression programs is therefore central to understanding gene regulation, and to interpreting the non-coding variants that disrupt it (4).

Part of the answer may lie in the position of TF binding sites. Examining transcription from the perspective of individual transcription start sites (TSS) showed that many TFs, including canonical activators such as NRF1, NFY and Sp1, can both activate or repress initiation depending on their precise position relative to the TSS (5, 6). TF binding-site position influences both the frequency and location of initiation. Most TFs are therefore not simply activators or repressors as traditionally described, but both; their regulatory function is position dependent. Shifts of just 2-5 bp can substantially alter TF binding site function, while shifts of 30-60 bp can potentially reverse it. These distances fall an order of magnitude below the resolution of ChIP-seq or ATAC-seq (5, 7), methods conventionally used in the field. Decoding the spatial grammar requires transcription to be resolved at single-nucleotide resolution and interpreted from the perspective of individual TSSs, highlighting TSSs as essential reference points for decoding gene regulation in encoded in DNA.

Massively parallel reporter assays (MPRAs) provide a powerful approach to studying regulatory phenomena in a controlled setting (6, 8–10) and recent advances make them well suited to systematically dissect the spatial grammar. TSS-MPRA combines high-throughput simultaneous analysis of regulatory sequences with nucleotide-resolution mapping of TSSs (5, 11), enabling isolation and direct attribution of transcriptional activity to individual sequences. This is essential not determining where individual TF binding sites direct initiation and thereby defining their spatial preferences. It also distinguishes insert-driven initiation from background transcription arising from the plasmid backbone (12).

Here, we leverage TSS-MPRA to define the autonomous spatial grammar of 68 TF binding sites and three core promoter elements at single-base-pair resolution. We find that each TF binding site exhibits a distinct spatial-functional profile, with most supporting both activation and repression depending on position. The extent to which local sequence influences this selection varies with the positional tolerance of the individual binding site, revealing distinct spatial constraints on how TFs and core promoter elements guide transcription initiation.

Here, we leverage TSS-MPRA to systematically define the autonomous spatial grammar of 68 TF binding sites and three core promoter elements at single-base-pair resolution. We find that each TF binding site exhibited a distinct spatial-functional profile, most with both activating and repressing positions. Each site also defines a characteristic window for transcription initiation, depending on the site’s positional tolerance, within which local DNA sequence finetunes TSS selection. Together, these findings establish spatial grammar as a measurable property of individual TF binding sites and reveal a diverse vocabulary of positional rules governing transcription initiation.

## RESULTS

### Synthetic sweeps isolate the autonomous positional function of individual TF binding sites

Understanding how the position of each TF binding site influences transcription initiation is a critical step toward decoding the spatial grammar of regulatory DNA. To define these rules, we designed a massively parallel reporter library in which individual TF binding sites are systematically repositioned in 1-bp increments within an otherwise constant sequence, allowing their autonomous positional functions to be measured with high sensitivity. Each TF binding site was inserted at a defined position within a 151-bp synthetic backbone depleted of TF binding sites, flanked by constant adapters and tagged with a unique 13-nt barcode (Fig. 1A, Table S1). Our library comprised 68 common human TF binding sites (13), four core promoter elements (the Initiator (14), proximal sequence element (PSE), Downstream Promoter Region (15), and TATA box (16), and two motif-free control sequences. Each TF binding site was assayed at 123 positions in both orientations, giving 17,958 constructs, together with 10 barcoded empty backbones (17,968 in total). The 68 TF binding sites analyzed are predicted to be recognized by 297 human TFs expressed (TPM >1) in at least one of the three human cell lines assayed (13, 17), Table S2).

**Figure 1:**
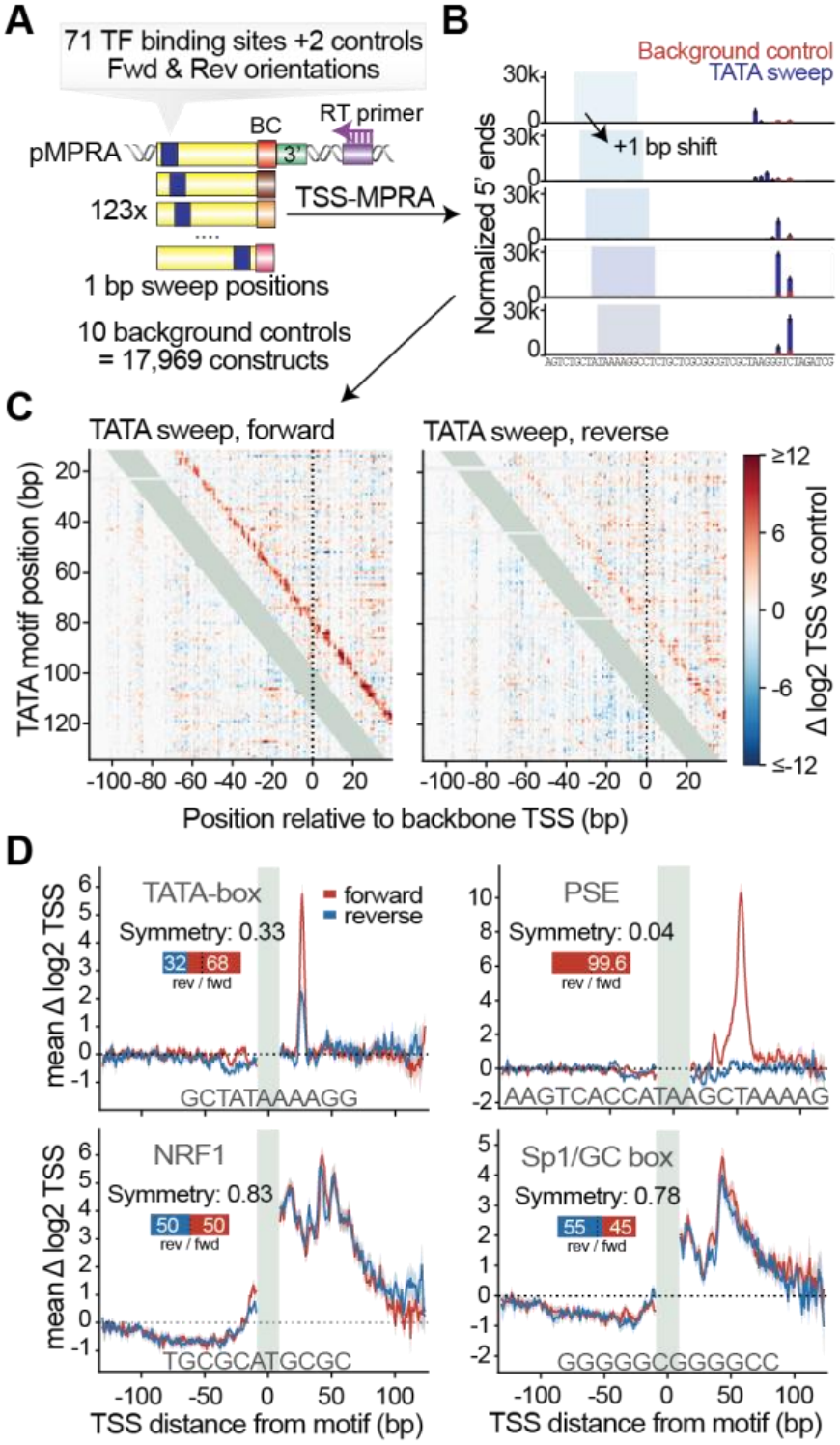
Definition of autonomous position dependent transcription factor binding site function. (*A*) Design of the TF binding site sweep. Binding sites, or motif-free controls, were moved in 1-bp steps across 123 positions of a synthetic backbone depleted of TF binding sites. Each construct carries a unique 13-nt barcode. (*B*) TSS-MPRA initiation of the TATA box (blue) and matched motif-free control at the same position and orientation (red) across a 5 bp window. Error bars, s.d., shown above 2% of the axis maximum. (*C*) Initiation across the TATA box sweep in forward and reverse direction in HEK293T cells, relative to matched controls. Each row is one construct, ordered by TF binding site position in the backbone (sage diagonal). Grey, constructs absent from the sweep library (6/246), *n* = 4 biological replicates. (*D*) Mean initiation driven by the TATA box (D), PSE (F), the Sp1/GC-box (H) and NRF1 binding site (K) across all positions, as a function of distance from the center of TF binding site, in forward (red) or reverse (blue) orientation, relative to matched controls. Bar: Directionality, the share of signal contributed by forward- (red) and reverse-oriented (blue) constructs. Dashed line, 50%, expected when a site functions equally in either orientation. Inserted TF binding site sequence, top left; shading, s.e.m. across positions; Symmetry score, overlap of the normalized forward and reverse activating profiles (1, initiation placed identically in both directions; 0, no symmetry).

Sequencing of the cloned plasmid pool confirmed broad and even library representation (FigS1. 1A,B). Of the 17,968 constructs, 23 (0.13%) were undetected, while 17,757 (98.8%) exceeded the 50-read threshold required for reliable normalization (11) and were retained for analysis. Activity and TSS usage of these constructs was measured simultaneously by TSS-MPRA in biological quadruplicates in HEK293T cells (Pearson *r* = 0.98, Spearman ρ = 0.97; Fig. S1C). As no DNA sequence is truly transcriptionally inert, every measurement was normalized to the backbone and matched controls (None1, None2). These controls substituted a scrambled TF binding site at the same backbone position and in the same orientation, accounting both for the backbone’s intrinsic initiation landscape and for the effects of replacing sequence at that position. As illustrated for the TATA-box (Fig.1C), this approach enabled direct measurement of both the activity and initiation patterns directed by each sequence. This design provides a systematic framework for defining the autonomous, position-dependent functions of individual TF binding sites.

Sweeping the TATA box revealed highly focused initiation, approximately 31 bp downstream of the TATA 5’T (Fig. 1C), as expected (18). Relative to matched controls, elevated initiation formed a diagonal band that tracked with TATA-box position. Collapsing the sweep by the distance between the TSS and the TF binding site center yielded a single sharp peak at approximately 30 bp downstream for the TATA box (Fig. 1D). Distinct profiles observed for of TF binding sites, further validating our approach (Fig. S2). Because each TF binding site was tested in both orientations, the sweeps also allowed us to quantify binding site directionality and symmetry, defined as the normalized spatial overlap between forward and reverse initiation profiles. The TATA box favored forward initiation (67%,(19). The proximal sequence element (PSE), bound by SNAPc (20), was unidirectional, as expected (21); 99.6% of its activating signal came from forward-oriented constructs, corresponding to a symmetry score of 0.04 (Fig. 1D). By contrast, the near-palindromic NRF1 site, whose reverse complement differs from the forward sequence only by a single-base offset, returned 50% and a symmetry score of 0.83 (Fig. 1D). The Sp1/GC box was also largely orientation independent, with 45% of its signal from forward-oriented constructs and a symmetry score of 0.78, directing initiation approximately 42 bp away in either orientation (Fig. 1D). Together, these results show that individual TF binding sites can be sufficient to specify the position of transcription initiation and exhibit distinct spatial and orientation-dependent functional profiles.

### High throughput definition of position-dependent transcription factor function

To systematically and comprehensively characterize position-dependent TF binding site function, we extended the positional sweep analysis to our full library. We distinguished functional from inert elements by scoring each positional profile against the corresponding controls, identifying position-dependent activity for a subset of the 71 TF binding sites assayed (Fig. 2). Using a log₂ 2-fold threshold, 26 of the 71 elements showed substantial average activity in HEK293T cells. Four sites showed significant average repressive activity. Mapping the 71 elements to the CODEBOOK motif-cluster catalogue (17) and generating RNA-seq data revealed that whether a TF binding site was functional was often, but not always, predicted by the expression of its cognate TFs (Table S2).

**Figure 2:**
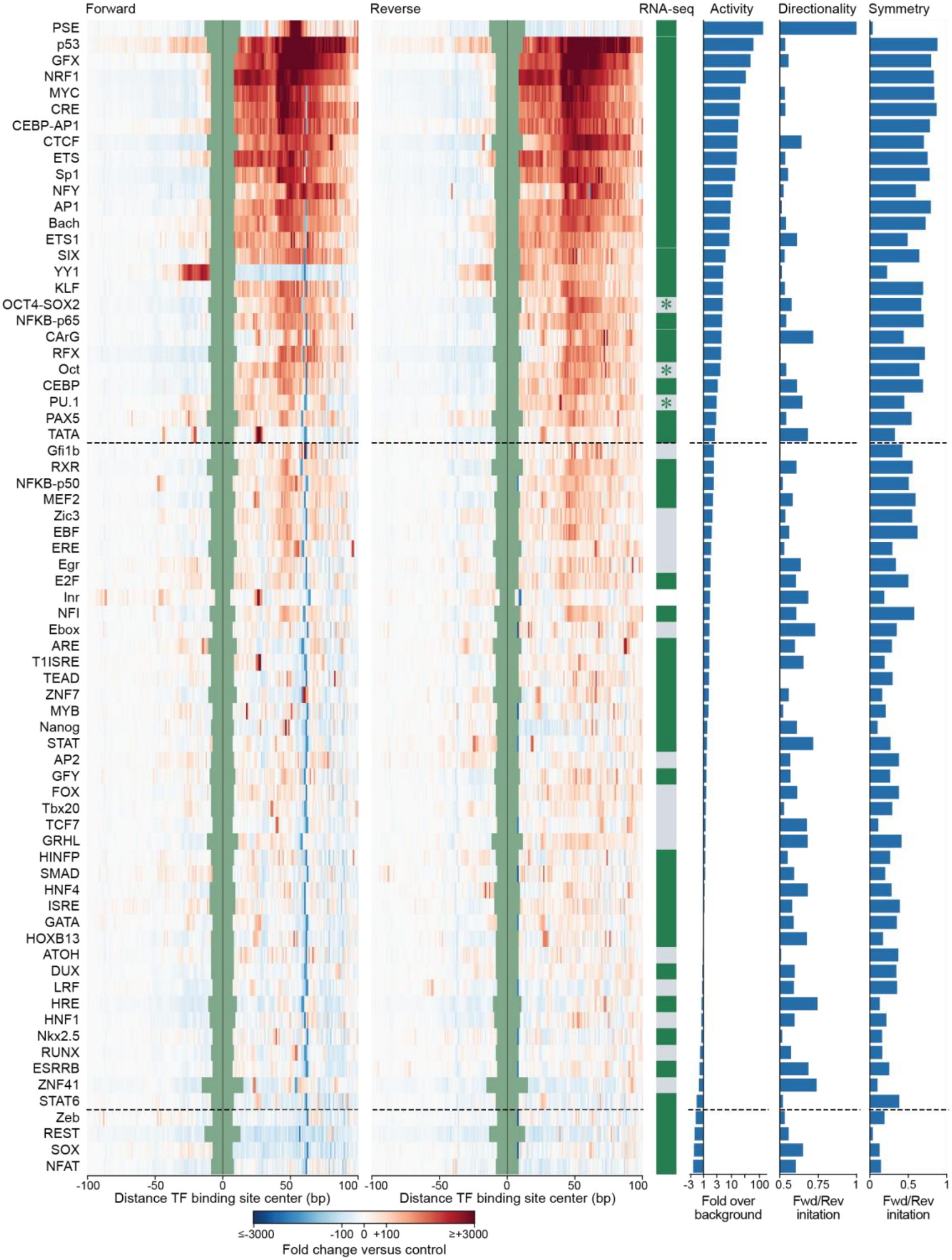
Individual TF binding sites have distinct position-dependent function profiles. Heatmaps show normalized fold change of forward and reverse initiation activity for all 71 library elements in HEK293T cells, ordered by fold over background. The dashed line marks the twofold activity threshold, exceeded by 26 elements for activation and four for repression. Right, RNA-seq expression of cognate TFs (green, TPM >1; green asterics marks likely binding paralog TF expression), transcriptional activity (fold over background), directionality (forward/reverse initiation), and symmetry of the forward and reverse profiles. Data represent the mean of four biological replicates.

Several striking features emerged from this analysis. First, most TF binding sites directed transcription initiation downstream of their position, with activity concentrated approximately 20-80 bp away. YY1 was a notable exception, preferentially supporting initiation upstream of the element, as detailed previously (5). Second, although most functional elements predominantly promoted initiation (26/30 high confidence pattern), four TF binding sites, REST, ZEB, NFAT, and SOX (22–24), exhibited predominantly repressive activity. Third, most TF binding sites functioned equally in both orientations. Of the 26 elements exceeding the activity threshold, 16 had directionality scores below 0.55, indicating near-equal contributions in either orientation. Symmetry scores among the strongest elements ranged from 0.60 to 0.88. The PSE represented an extreme exception, with 99.9% of its signal arising from a single orientation and a symmetry score of 0.04. Fourth, individual TF binding sites could both increase and decrease transcription initiation depending on their position. Every element over the activity threshold exhibited positions at which initiation exceeded the matched control and others at which it fell below, demonstrating that the balance between activation and repression is determined by position.

### Position dependent function is largely conserved across cell types when cognate TFs are expressed

To determine whether the positional preferences of individual TF binding sites are conserved across cellular contexts, we repeated the TSS-MPRA sweep experiment with same library in HCT116 (n = 3) and HepG2 (n = 4) cells. Most binding sites that were active across all three cell lines showed similar position-dependent profiles, with comparable preferred distances and activity levels. For example, the ETS site, Sp1/GC box, and many others recognized by TFs expressed in all three cell lines exhibited highly similar profiles across cell types (Fig. 3A-C; Fig. S3A,B). In contrast, binding sites whose cognate TFs were restricted to particular cell types showed corresponding cell-type-specific activity. Examples included HNF4 and HNF1 sites in HepG2 cells (Fig. 3D,E) or the PAX5 site in HEK293T cells (Fig. S3D). Some binding sites recognized by multiple members of the same TF family showed subtle but clear differences. For example, the AP-1 bZIP site, recognized by FOS and JUN TFs, showed an altered profile in HCT116 cells, where both FOS and JUN TFs were expressed, compared with HEK293T and HepG2 cells, where FOS TF expression was negligible (Fig. S3E).

**Figure 3.**
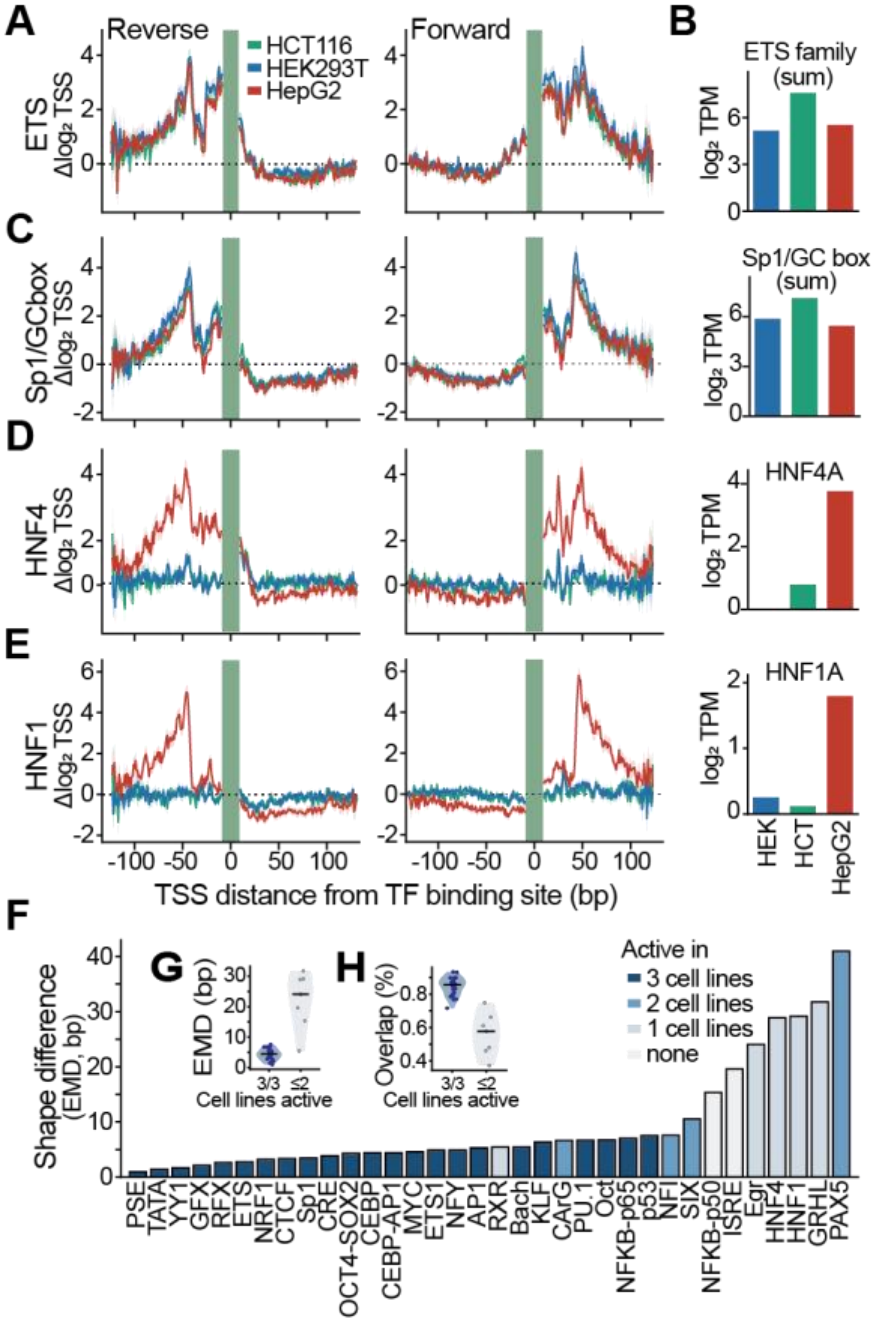
Position dependent function is highly conserved. (*A–E*) Positional profiles are similar when cognate binding TFs are expressed. Forward and reverse profiles relative to for four TF binding sites (sage) across 123 positions in HEK293T, HCT116, and HepG2 cells. Data show the log₂ difference in initiation from matched motif-free controls; shading indicates SEM. (*B*) Expression of predicted cognate TFs as log₂(TPM + 1); expression is summed across family members where indicated. ETS and Sp1 profiles are similar across cell lines, whereas HNF4 and HNF1 direct initiation predominantly in HepG2 cells, where their cognate TFs are expressed. (*F*) Similarity of position function profiles: Earth mover’s distance (EMD) between positional profiles across cell lines for each TF binding site active in at least one cell line, ranked by similarity. Bars shadings indicates the number of cell lines in which each site exceeded the activity threshold. (*G, H*) EMD and positional overlap, respectively, comparing sites active in all three cell lines with those active in only one. Points represent individual binding sites; bars indicate medians.

To quantify these differences across the full library, we compared positional profiles between cell lines using Earth mover’s distance (EMD; Fig. 3I). Binding sites active in all three cell lines showed a median positional distance of 4.4 bp, against 28.9 bp for sites active in only one cell line (P = 5.9 × 10⁻⁴, Mann-Whitney test; Fig. 3J). An independent measure we used positional overlap between profiles (see methods), which showed the same distinction (0.86 vs 0.48 for three vs two and one line; P = 4.1 × 10^-5^ Fig. 3K, Fig. S3F). Thus, binding sites active across cell types generally retained similar positional preferences, whereas sites with cell-type-restricted activity showed greater variation.

We next assessed the extent to which individual TF binding sites or core promoter elements could direct transcription initiation autonomously, allowing us to determine their position dependent function. Overall, 39 of the 68 TF binding sites assayed drove initiation more >2-fold above background in at least one cell line, each with a characteristic spatial-functional profile (Fig. S4). Of the remaining 28 sites, only two, Tbx20 and GATA, had no cognate TF expressed indicating that expression alone was not sufficient for autonomous initiation. However, as with NFkB or NFAT, a posttranscriptional signal may be required for activation (24 ; Fig. S5A). Nine sites, including LRF repressed the empty-backbone control >1.5-fold (Fig. S5B). Among the four core promoter elements, the TATA box and PSE were activating on average, whereas the Initiator did not produce sufficient activity on their own to define a position-dependent profile. Together, these data show that many TF binding sites potently directed transcription initiation on their own and establish spatial grammar as a distinct and measurable property of each TF binding site that is conserved if bound by the same TFs.

### Periodic constraint is largely absent from autonomous TF binding sites

In regulatory DNA, many TF binding sites are positioned with approximately 10.5-bp periodicity in the region -120 to -40 bp upstream of TSSs (5, 25), consistent with preferential positioning on the rotational surface of the DNA helix. In our synthetic sweep, each TF binding sites is investigated in isolation. We therefore next explored whether this periodicity is an intrinsic property of individual TF binding sites or emerges from regulatory context. To establish the genomic reference, we integrated nascent TSSs maps defined by capped small RNA-seq (5) and quantified the distribution of TF binding site motifs relative to these TSSs in HEK293T cells.

Fourier analysis of motif occurrence between -120 and -40 bp relative to native TSSs recapitulated the periodicity previously reported in U2OS cells (5), including NFY (10.2 bp), NRF1 (11.1 bp) and ETS (10.3 bp; Fig. 4A, Fig. S6). Applying the same analysis to the TSS-MPRA revealed a different picture. Although some TF binding sites, including NFY, retained a strong periodic component (10.1 bp), demonstrating that the assay can resolve helical periodicity when it contributes to autonomous initiation, many others did not (Fig. 4B,C). Despite being among the most strongly periodic motifs in the genome, NRF1 showed substantial transcriptional activity but no detectable helical periodicity when assayed autonomously in the TSS-MPRA.

**Figure 4.**
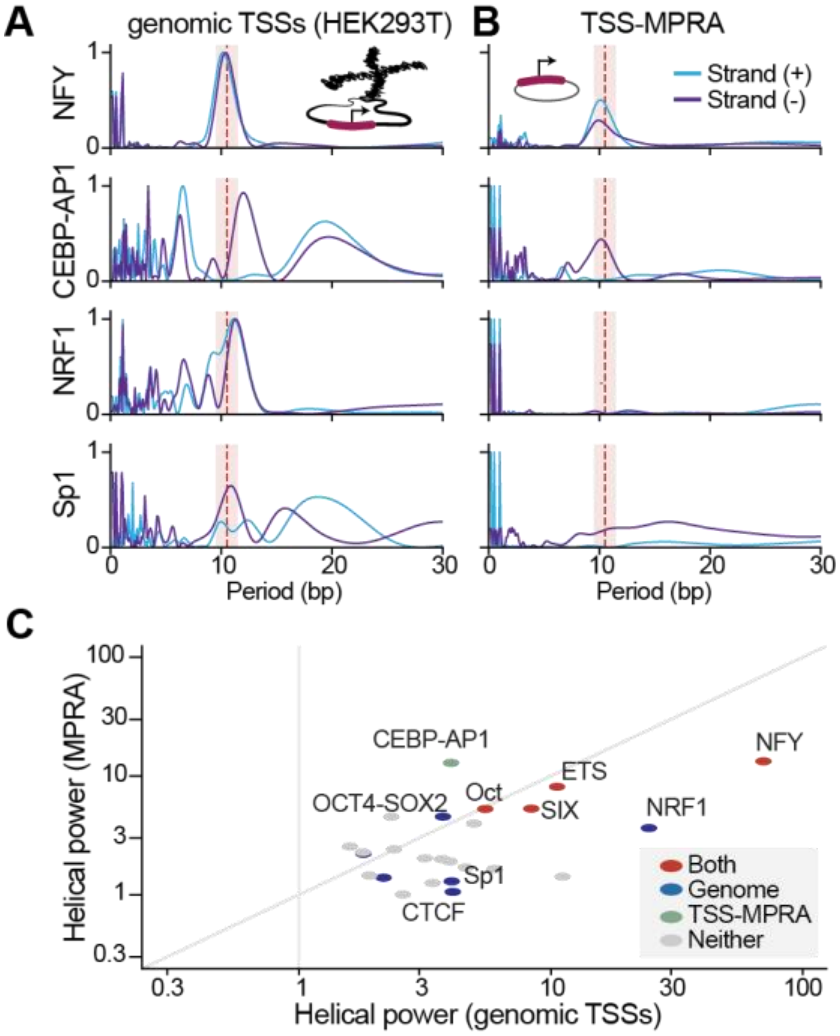
Helical periodicity is largely absent from autonomous TF binding sites. (*A*) Many TF binding sites including NFY, NRF1 and Sp1/GCbox have preferred 10.5 bp helical positioning relative to active TSS in HEK293T cells, as shown by Fourier analysis of motif positions between -120 and -40 bp relative to TSSs. CEBP-AP1 exhibited a periodicity near 13 bp. Shading marks the 9.5–11.5-bp interval; dashed line marks 10.5 bp. (See Fig. S6 for all active TF binding sites). (*B*) Fourier analysis of TSS-MPRA initiation profiles. NFY retains periodicity near 10.5 bp, whereas most sites with genomic periodicity do not show comparable periodicity when assayed autonomously. CEBP-AP1 shows a shift toward 10.5 bp. (*C*) Helical power is higher in genomic regulatory elements versus individual TF binding sites assayed by TSS-MPRA. Colors indicate whether the helical interval falls within 10.5 bp peridicity in the genome only (blue), TSS-MPRA (sage), both (red), or neither (grey). The diagonal indicates equal power.

Overall, 11 of the 26 TF binding sites studied here exhibited periodicity at native TSSs, but only four (ETS, NFY, OCT, and SIX) showed periodicity in both settings. Even for these sites, periodicity was generally weaker in the MPRA. For example, the NFY periodicity score decreased from ∼4 fold in the MPRA (Fig.4C, Fig. S6). Only one element, CEBP-AP1, showed stronger periodicity in the MPRA than in the genome. Together, these results indicate that helical periodicity is not an intrinsic requirement for most individual TF binding sites to direct transcription initiation but rather enforced through additional context.

### Transcription factor and local DNA sequence jointly orchestrate initiation, to varying degrees

Averaging positional profiles across the 26 elements exceeding the >2-fold activity threshold in HEK293T cells revealed where individual TF binding sites most readily direct transcription initiation (Fig. 5A). The aggregate profile peaked at −53 bp relative to the TSS, while individual elements exhibited a median peak position of −51 bp (interquartile range: −52 to −43 bp, Fig. 5B). Individual elements nevertheless showed distinct positional preferences: the TATA box at −27 bp, the PSE at −53 bp, NFY at −63 bp and YY1 at +15 bp relative to the motif center. Some TF binding sites had very sharp peaks, while other were broad (Fig. S4). To test whether these preferences reflect their native genomic spacing, we compared them with the position of maximum motif occurrence around native HEK293T TSSs defined by csRNA-seq. Across all 26 TF binding sites exceeding the activity threshold, the preferred position in the MPRA differed from the genomic maximum by a median of 6 bp, closer than expected under random pairing (p = 0.001, Fig. S7A). TF binding sites most deviating included those of bZIP family (CNC-bZIP, AP1, CEBP), ETS family (ETS1, PU.1), p53, CTCF, CArG and CTCF. Positional activity preferences measured on a motif-depleted plasmid therefore often recapitulate the spacing found at chromosomal promoters.

**Fig.5:**
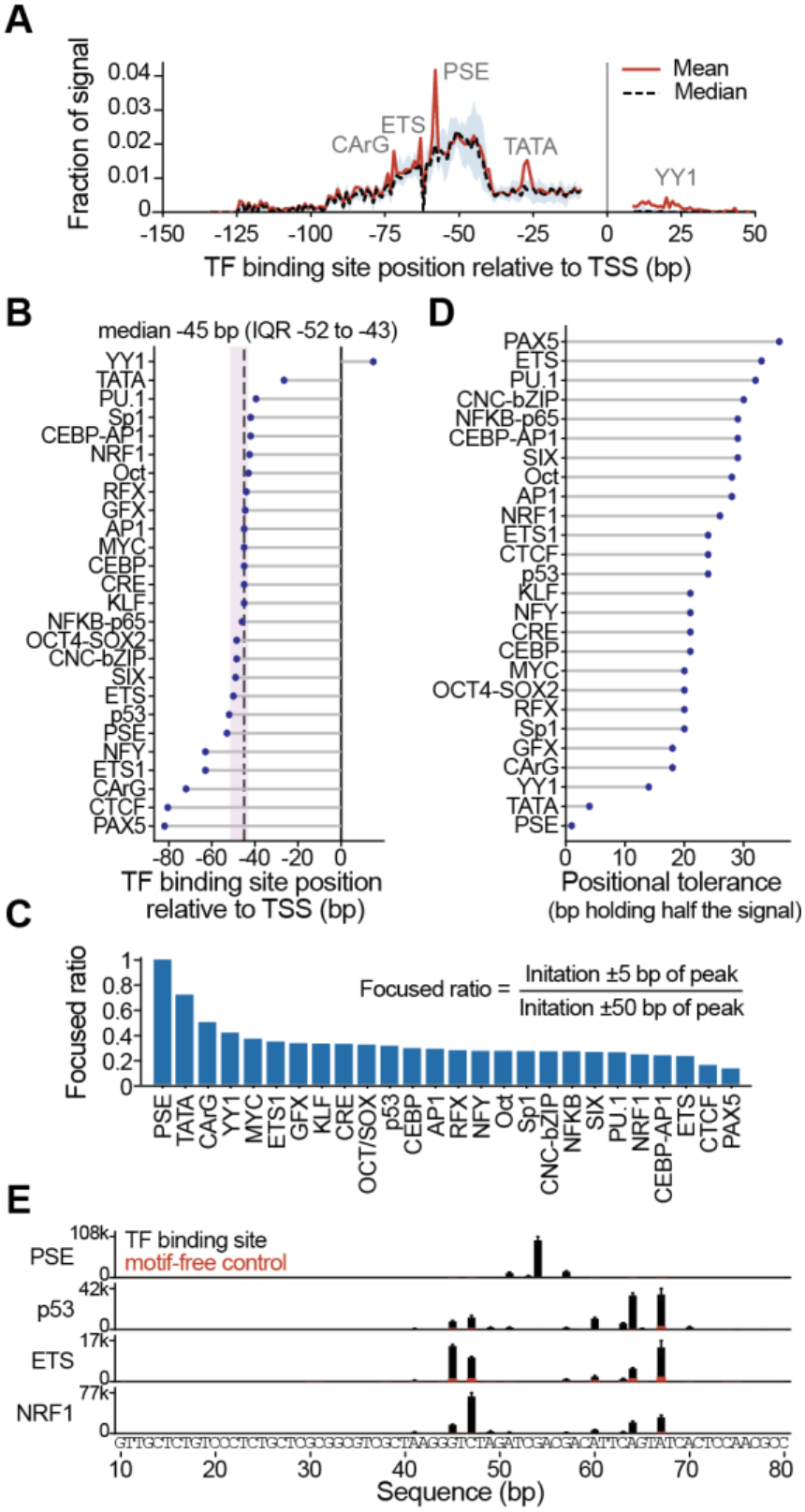
TF binding sites differed substantially in their initiation pattern and positional flexibility to support transcription initiation. (*A*) Median and mean regulatory inflence relative to the TSS: Aggregate activation potential profile across all 26 TF binding sites with >2-fold active over controls in HEK293T cells. Forward and reverse profiles were summed and normalized to unit area for each element; red, mean; black dashed, median. Ticks indicate the preferred position of each element. (*B*) Position where each TF binding site drove RNA polymerase II initation the most, defined as the maximum of its summed forward and reverse profile. Dashed line, median; shaded band, interquartile range. YY1 is the only element with a preferred initiation position upstream of the binding site. (*C*) Initiation focus, defined as the fraction of each TF binding site or core promoter elements initiation signal within ±5 bp of its peak. Individual TF binding sites supported both focused (i.e., PSE, TATA box) or dispersed initation (i.e. p53, NRF1). (*D*) Positional tolerance of TF binding sites, defined as the width of the narrowest contiguous window containing half of the initiation signal. Core promoter elements show narrow positional tolerance, whereas many TF binding sites support initiation across broader intervals. (*E*) Example initiation profiles of four individual TF binding sites (black) with the motif-free control (red) overlaid. Each site was inserted at the same location (backbone position 34), with distance in bp from the site’s center shown on the x-axis.

TF binding sites also differed in the spatial patterns of initiation they individually directed, ranging from highly focused initiation, as observed for PSE and TATA, to more dispersed initiation, as observed for ETS and bZIP elements (Fig. 5C). Notably, a single copy of some TF binding sites, including p53, ETS, and NRF1, was sufficient to autonomously support dispersed transcription initiation (Fig. 5D, Fig. S7B,C).

TF binding sites also differed substantially in their positional tolerance, the width of the window over which they supported transcription initiation (Fig. 5E). We quantified positional tolerance as the narrowest window containing half of an element’s total initiation signal. Core promoter elements were remarkably constrained: even in the absence of an Initiator, PSE and TATA directed initiation within windows typically spanning 1 bp and at most 4 bp (Fig.1B, Fig. S7D-G). By contrast, sequence-specific TF binding sites supported initiation across substantially broader windows, ranging from 14 bp for YY1 to 20–21 bp for NFY, SP1, NRF1, and MYC, and 33 bp for ETS (Fig. 5E). These differences reflect distinct degrees of positional specificity rather than simply differences in transcriptional activity. Thus, core promoter elements establish a highly constrained initiation register, whereas sequence-specific TF binding sites generally tolerate a variable degree of broader distances between the binding site and the TSS.

### Position tolerance of TF binding sites to initiate transcription determines how far local DNA sequence can shape TSS selection

The spatial grammar of individual TF binding sites could reflect constraints on initiation spacing imposed by the bound TF, local DNA sequence preferences, or an interplay between the two. In our library, every TF binding site is swept through the same motif-depleted backbone, so each is offered an identical set of potential TSS. Any difference in the composition of TSS observed is therefore a property of that TF binding site, not of its context, allowing to distinguish these scenarios. A TF binding site that strictly enforces a fixed spacing places initiation wherever that distance falls, so TSS-proximal sequence bias would be close to arbitrary; a TF binding site that tolerates a range is more likely to let initiation settle on a more favorable initiator or initator-like sequence.

As at endogenous TSSs, initiation in TSS-MPRA preferentially occurred at A, enriched 3.3-fold over backbone composition (Fig. 6A,B) and 6.1-fold when preceded by a pyrimidine at −1. Furthermore, TSSs starting at A were on average 5.9-fold stronger than those starting at other bases, with G being the next, while C and T were largely disfavored (Fig. SX), consistent with the preference of the RNA polymerase II machinery to start at A (14, 26).

**Fig.6:**
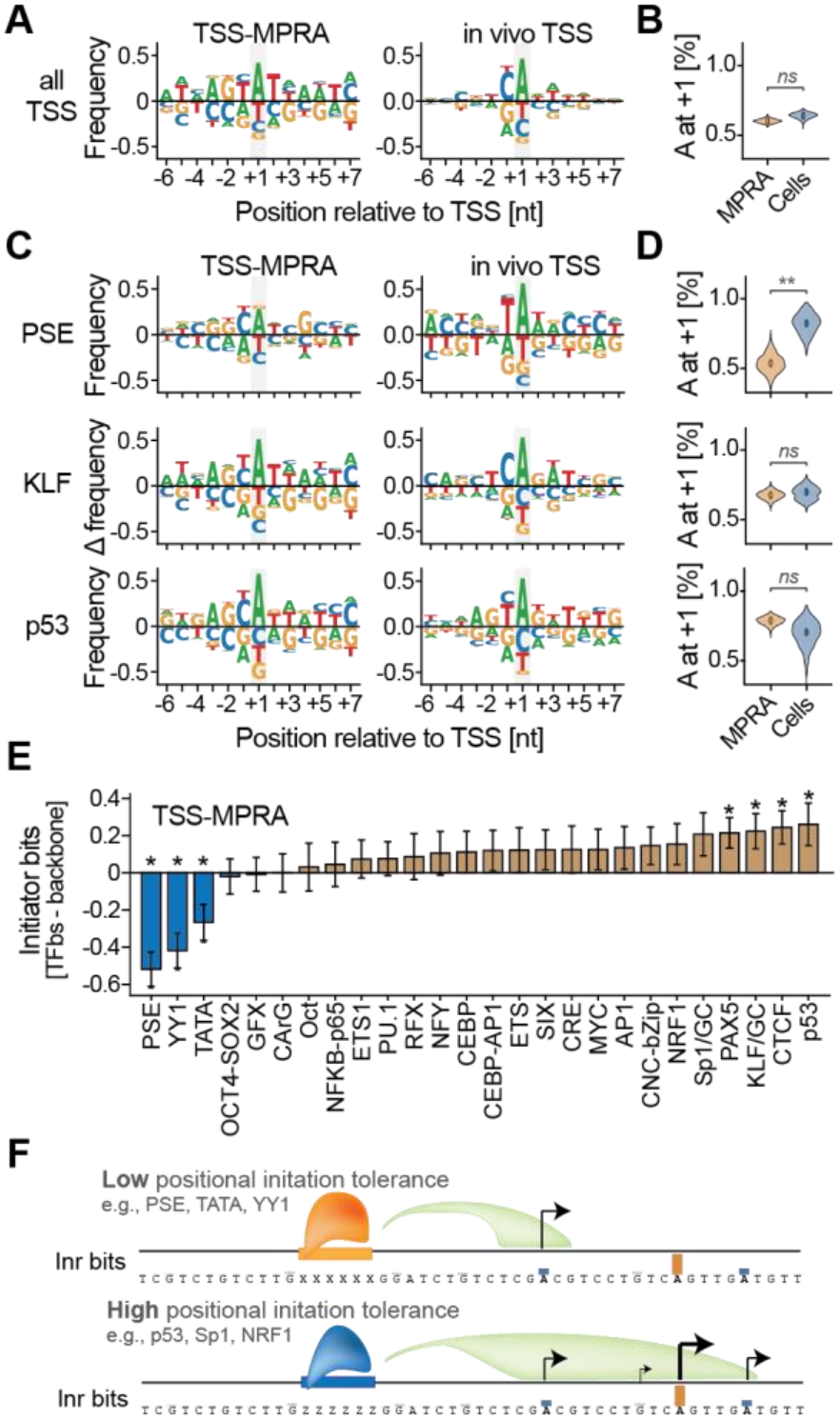
Transcription factor-dependent positional initation tolerance and local DNA sequence jointly shape transcription initiation. (*A*) Nucleotide composition of initiation sites of TSS-MPRA and nascent cellular TSS as captured by csRNA-seq in HEK293T cells. Both data show preference of A at +1 and a pyrimidine at −1, with depletion of T, C or G at +1. (*B*) Violin plot of TSSs fraction with A at +1 in TSS-MPRA and genomic TSSs. ns, not significant. (*C*) Nucleotide composition of PSE, KLF, and p53-associated TSSs derived from sweeping them across the same background sequence using TSS-MPRA (left) and at genomic TSSs (right). Genomic TSSs were selected based on binding-site occurrence within +50/-150 of the TSS. (*D*) Fraction of TSSs with A at +1, comparing TSS-MPRA and genomic TSSs. (*E*) Variation in flexibility of TF binding sites or core promoter elements to allow selection favored initiation sites. Change in Initiator bit information for each of the 26 TF binding sites with >2-fold activity over matched controls in HEK293T cells. Core promoter elements, including PSE and TATA but also YY1, reduce initiator information relative to the backbone, suggesting constrained positional initiation tolerance whereas several TF binding sites increase it. Initiator information was calculated as Kullback–Leibler divergence of nucleotide composition at −1 and +1 (see Methods). Bars show the difference from the backbone sequence; error bars indicate the standard error, Asterisks indicate unadjusted *P* < 0.05. (F) Model for TSS selection: TF binding sites establish positional windows of differing widths within which transcription initiation can occur. Within these windows, local DNA sequence, such as Initiator-like sequences, further influence TSS selection. Highly constrained elements such as TATA permit little positional flexibility, limiting the influence of local DNA sequence preferences. More positionally tolerant elements, such as p53, Sp1/GC box, or NRF1 provide a broader window in which favorable Initiator sequences have greater opportunity to influence the precise position of initiation.

Despite functioning within the same backbone, different TF binding sites showed visibly distinct TSS-proximal nucleotide preferences (Fig. 6C). TF binding sites showed distinct TSS-proximal nucleotide preferences (Fig. 6C). For example, PSE-, KLF-, and p53-dependent initiation showed distinct Initiator-like sequences, with A at +1 in 54%, 68%, and 78% of TSSs, respectively, compared with 60% for the motif-free backbone.

Extending this analysis across all assayed TF binding sites active in HEK293T cells, we quantified the effect as initiator information, the Kullback–Leibler divergence of base composition at −1 and +1 from each site’s own flanking sequence. Normalized to control (1.27 bits), the PSE, YY1 and TATA had weaker enrichment of Initiator-like sequence preferences (0.76, 0.86 and 1.01 bits, respectively). By contrast, other TF binding sites such as KLF/GC box, CTCF, or p53 showed significant enrichment (up to 1.53 bits, Fig. 6D). An independent measure also gave the same pattern. The ratio of initiation at an A versus C ,T, or G was 4.4, 4.8 and 5.5 for PSE, YY1 and TATA, against 5.8 for the backbone and 10.9, 13.6 and 21.3 for KLF, Sp1 and p53 (Spearman ρ = 0.93, P = 0.003; Fig. S8 A,B). Together, these measurements indicate that TF binding sites differ in their tolerance to support initiation spacing: highly constrained TF binding sites or core promoter elements establish a narrow initiation window, whereas positionally more tolerant sites allow local DNA sequence to exert a greater influence over TSS positioning (Fig. 6E). Thus, TSS selection reflects the interplay between TF binding-site positioning and local DNA sequence.

## DISCUSSION

Here, we establish a framework to systematically detail the spatial grammar of individual TF binding sites. By sweeping 71 elements through 123 positions of a fixed, motif-depleted backbone in both orientations and capturing transcription initiation at base resolution, TSS-MPRA successfully characterized how TF binding sites position relates to where they are active (11). This revealed that each TF binding site or core promoter elements has a characteristic spatial-functional profile that is largely conserved across human cell lines where the corresponding TF is active. Most profiles included both activating and repressive positions and differed markedly in how narrowly they constrained initiation windows, and thus the influence of DNA sequence on TSS selection. These findings establish spatial grammar as a measurable property of individual TF binding sites, much like binding affinity, and reveal that different TF binding sites, such as ETS, p53, or NRF1, encode distinct positional rules for directing transcription initiation.

Our results further suggest that TSS selection reflects an interplay between the positional constraints imposed by a bound TF and local DNA sequence preferences. Pioneering work proposed that TFs guide RNA polymerase to a region where the Initiator fixes the TSS (27–29), a concept initially framed for the TATA box and later extended to TATA-less promoters (27, 30). Our analyses of 68 TF binding sites and three core promoter elements strengthen this model at scale. A bound TF acts like a flashlight, illuminating a region within which initiation can occur, while local sequence selects the most favorable TSS inside it. The width of this illuminated region, the positional tolerance, is itself a characteristic property of the bound TF. Narrowly constrained TF binding sites or core promoter elements, such as TATA, PSE and YY1, leave relatively little latitude for initiation to shift to nearby Initiator-like sequences. More positionally tolerant sites, including ETS, Sp1/GC box, NRF1, and p53, define a broader region in which initiator-like sequences fine-tune the exact TSS. By systematically sweeping each site through the same backbone, TSS-MPRA also allowed us to quantify and rank the positional tolerance of individual TF binding sites.

This interplay may also have shaped the organization of endogenous promoters. Initiation in TSS-MPRA follows nucleotide preferences similar to those observed at native TSSs, indicating that the assay captures sequence preferences relevant to transcription initiation in cells. At the same time, the distinct initiation nucleotide preferences associated with PSE in the MPRA and at endogenous promoters suggest that native promoter sequences can further tune initiation within the positional constraints established by the core promoter element. This raises the possibility that promoter evolution has optimized local sequence composition in relation to the spatial grammar of its regulatory elements, coordinating TF positioning with the selection of favorable TSSs (31, 32). Local sequence can also have the opposite effect: when a TF binding site directs initiation toward less favorable nucleotides, such as C or T, initiation is reduced. Thus, local sequence can both promote and constrain initiation within the region defined by a bound TF.

Comparing genomic motif distributions with autonomous activity suggests that TSS selection at endogenous regulatory elements involves cooperative contributions beyond those of individual TF binding sites and local DNA sequence. Although 11 of 26 TF binding sites showed helical periodicity relative to native TSSs, only four retained detectable periodicity when assayed individually by TSS-MPRA in the same cells, and all showed reduced helical power. Thus, helical periodicity is not generally an intrinsic requirement for individual TF binding sites to direct initiation. Rather, it may emerge from the broader regulatory context, including neighboring TF binding sites, nucleosomes, and the organization of assembled promoters. This possibility is consistent with the stereospecific alignment of regulatory elements described for the SV40 early promoter (33), although the contributions of these contextual features remain to be established.

Several limitations of our study should be considered. First, all measurements were made in a single backbone, whose sequence and initiator landscape influence where initiation can occur regardless of the inserted binding site. However, given our readout across 123-positions, we expect testing the approximately 20,000 in a second backbone would primarily improve statistical confidence rather than identify central positional principles not revealed here. Second, the relatively low background activity of the motif-depleted backbone limits the assay’s ability to characterize classical repression. Nevertheless, we observed clear reductions in initiation associated with REST, ZEB, NFAT, and SOX binding sites (23, 24), demonstrating that individual TF binding sites can also suppress background initiation. Third, linking TF binding sites to specific TFs and their activity is inherently challenging. For one, many binding sites are recognized by multiple TFs (17), which can differ in their ability to support transcription initiation. Only 39 of 68 TF binding sites alone drove initiation on average more >2-fold above background in any line while four repressed it. Most sites that did not activate or repress initiation nevertheless had an expressed cognate TF (25 of 26 at TPM>1). Thus, TF expression alone was a poor predictor of autonomous binding-site activity. These observations further suggest that the set of binding sites capable of nucleating initiation is substantially smaller than the set recognized by expressed TFs. Transcription factor activity can also depend on factors beyond expression levels, including post-translational regulation and cellular localization. The repressive activity of the NFAT site, for example, was unexpected given the canonical activating function of NFAT. Because NFAT is predominantly cytoplasmic in unstimulated cells, this activity may reflect the sequence’s interaction with other cellular factors rather than NFAT itself (24). More broadly, these findings indicate that activity prediction of promoters or enhancers built on motif presence alone are likely to overcall, rather than underestimate activity.

Intriguingly, the identity of the TFs recognizing a binding site may also fine-tune its spatial grammar. The AP-1 bZIP site, for example, showed nuanced differences in positional function consistent with the distinct complements of cognate TFs expressed across cell lines (Fig. SXX). This suggests that although binding-site sequence establishes characteristic positional properties, the particular TF occupying it may finetune those properties. It further remains to be investigated if and to which extend the spatial grammar of some TF binding sites relies on co-dependencies. Precedent comes from the core promoter where single nucleotide alterations between the Initiator and DPE or MTE can be detrimental (34, 35). Beyond the core promoter, occupancy of the Ets-1 and PEBP2α sites in the TCRα enhancer requires a specific helical phasing relationship with a non-adjacent ATF/CREB site (36), and systematic analysis of TF pairs has identified hundreds of cooperative interactions with defined spacing and orientation preferences (8, 37). Exploring these nuances will be an important direction for future work.

Together, these findings provide a quantitative framework for understanding how individual TF binding sites and core promoter elements shape transcription initiation. Notably, each active binding site has a characteristic spatial-functional profile, often with both activating and repressive positions, and a distinct tolerance for TSS placement. When bound, the TF defines the region in which initiation is favored. The size of this region differs among binding sites while local DNA sequence fine-tunes the precise TSS within that region. By measuring these properties directly,

TSS-MPRA turns the spatial grammar into an experimentally defined feature of regulatory sequences, with implications for understanding promoter architecture, interpreting noncoding variation, and designing synthetic promoters.

## Abbreviations

TF: transcription factor
TSS: transcription start site
EMD: Earth mover’s distance
bp: base pair
nt: nucleotide
MPRA: massively parallel reporter assay

## OTHER

### Data Access

All sequencing data generated in this study have been submitted to the NCBI Gene Expression Omnibus (GEO; https://www.ncbi.nlm.nih.gov/geo/) under accession number GSE359306 (total RNA-seq) and GSE359305 (TSS-MPRA).

## Acknowledgements

We thank members of the Duttke lab for critical reading of the manuscript. This work was partially supported by WSU startup funds to S.H.D. and National Institutes of Health grants GM149520, HG014094, and OD03986 to C.B. This publication includes data generated at the UC San Diego IGM Genomics Center utilizing an Illumina NovaSeq X Plus that was purchased with funding from a National Institutes of Health SIG grant (#S10 OD026929).

## Author contributions

S.H.D. and C.B. designed the study. M.L.M. and S.H.D performed TSS-MPRA the experiments, B.C and S.H cloned the library. O.J.O., M.C, and S.H.D., performed the data analysis, S.H.D. wrote the manuscript. All authors edited and approved the final manuscript.

## Methods

[Supplemental material is available for this article.]

## Footnotes

[Supplemental material is available for this article.]

